# Technical artifacts cause false signatures of genomic erosion in a biodiversity hotspot

**DOI:** 10.64898/2026.12.02.770552

**Authors:** Joan Ferrer Obiol, Josephine R. Paris, Marty Kardos, Prashant Ghimire, William Hemstrom, Guillem Izquierdo-Arànega, Kristen C. Ruegg, W. Chris Funk

## Abstract

Liu *et al*. (*1*) compare genomes of museum specimens and modern samples of 62 songbird species from a biodiversity hotspot in China and conclude that, on average, they lost 43% to 49% of their genome-wide genetic diversity over five decades. We reanalyzed the published sequence data for the six species with the largest and smallest losses of genetic diversity, and show that the reported losses and the accompanying signal of population contraction arise from sequencing errors and DNA damage in the historical samples, artificially inflating the heterozygosity in the historical datasets. We argue that the errors produced by the bioinformatic handling of these data led to spurious results, raising a conservation alarm that the data do not support. We emphasize that while genetic indicators are crucial to conservation, technical biases must be ruled out before reports of genomic erosion are used to inform policy.

## Main

Museum collections offer an invaluable record of populations’ past genetic diversity, but comparing historical and modern genomes requires separating genetic change over time from the effects of DNA degradation. Historical DNA is generally fragmented and chemically damaged, and reads obtained from it contain more errors than reads from fresh tissue. If not accounted for, these errors can artificially inflate estimates of genetic diversity in historical samples.

Liu *et al*. (*1*) compared DNA extracted from toe pads collected in the 1960s and 1970s with DNA from tissue sampled between the 2000s and 2020s and reported that (i) all 62 species analyzed had lost on average 43% to 49% of their genetic diversity; (ii) Tajima’s *D* had risen in every species, which they interpreted as a signature of population contraction; and (iii) historical and modern samples were differentiated (*F*_ST_ of 0.05 to 0.10 in 61 species), which they interpreted as a shift in allele frequencies caused by genetic drift in declining populations.

Liu *et al*. estimated genetic diversity from genotype likelihoods (*2*), after rescaling base qualities with mapDamage (*3*) to account for DNA damage in the historical samples. To test whether their pipeline fully accounted for the effects of DNA degradation in the historical samples, we reanalyzed their data for the three species with the largest reported losses (*Chelidorhynx hypoxanthus*: -75.1%; *Enicurus scouleri*: -66.3%; *Trochalopteron subunicolor*: -63.3%) and three species among those with the smallest losses (*Leiothrix lutea*: -25.3%; *Eumyias thalassinus*: -23.6%; *Ficedula strophiata*: -21.8%). We first reproduced the published pipeline for the six species, following the authors’ methods and deposited scripts as closely as possible, and then modified the analysis to properly account for DNA damage and errors in the historical samples (Fig. 1).

**Fig 1.**
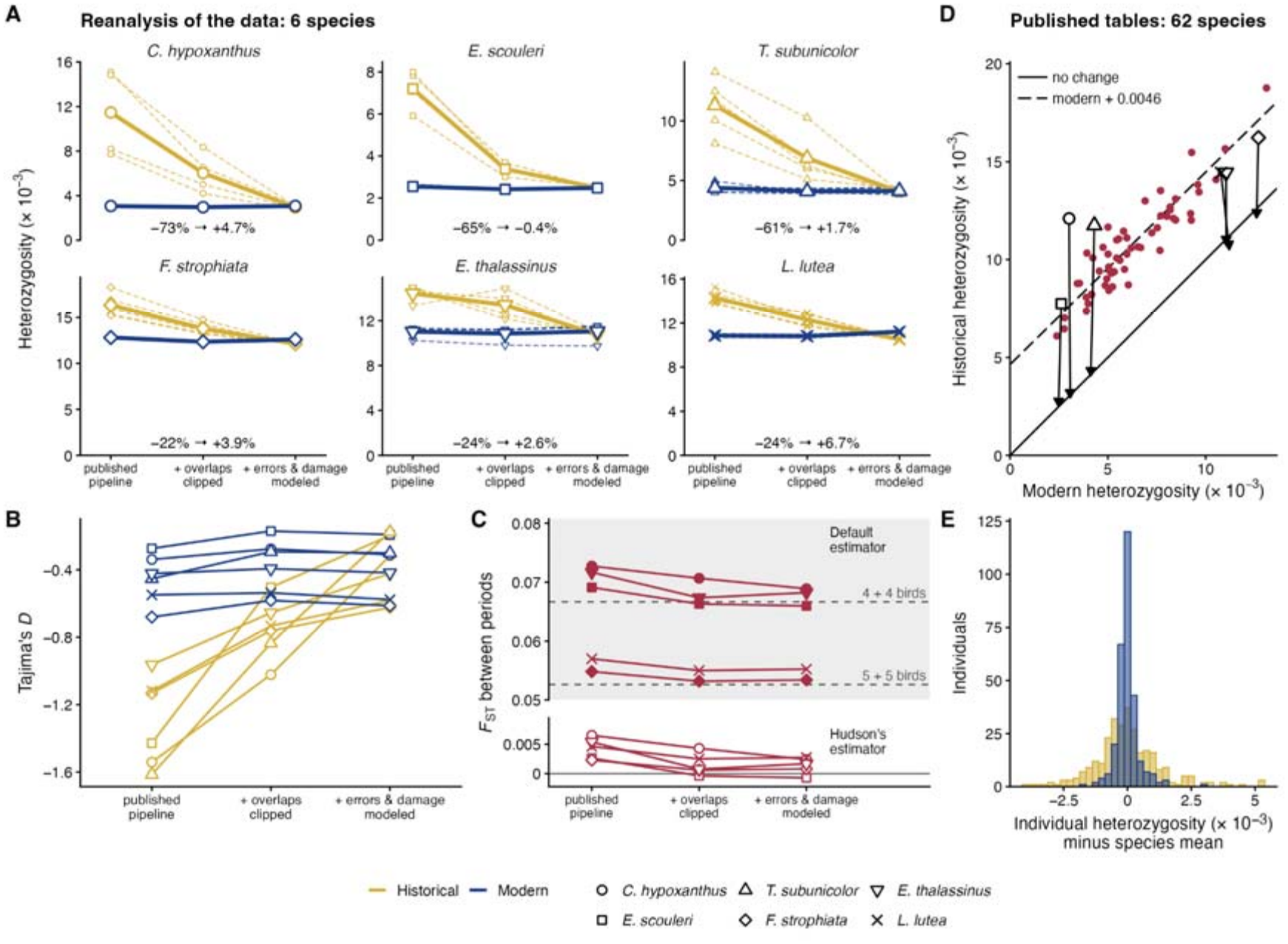
The reported loss of genomic diversity arises from DNA damage and bioinformatic processing artifacts. (A to C) Reanalysis of six species from Liu *et al*.’s (*1*) data in three cumulative steps: (i) the reproduced published pipeline; (ii) the same pipeline with overlapping read pairs clipped; and (iii) with overlaps clipped and sequencing errors and post-mortem damage modeled using ATLAS in place of mapDamage rescaling. (A) Heterozygosity of each individual (thin dashed lines) and the mean of each time period (thick lines) for historical (gold) and modern (navy blue) samples of the six species. The percentages are the difference from historical to modern at the first and last steps. (B) Tajima’s *D* of the historical and modern samples of each species. (C) Temporal *F*_ST_ between the historical and modern samples with ANGSD’s default estimator (filled symbols; estimator reported by Liu *et al*.) and with Hudson’s estimator (open symbols); the y axis is broken, and both parts are drawn to the same scale. Dashed lines mark the *F*_ST_ that the default estimator returns between two sampled populations with no differentiation: ∼0.067 for species with four historical and four modern individuals, and ∼0.053 for species with five and five. (D and E) The 62 species analyzed by Liu *et al*. from the original table S1. (D) Historical against modern mean heterozygosity of each species as reported in Liu *et al*. (*1*), with the line of no change (solid) and the line that best fits the 62 species (dashed). Arrows lead from the published values of the reanalyzed species to their values with errors and damage modeled. (E) Heterozygosity of each bird is normalized by subtracting the mean of the birds of its species and time period, for the 294 historical and the 294 modern birds.

The reproduced pipeline, which included mapDamage rescaling, showed the original reported losses of heterozygosity (range across the six species: 22% to 73%, compared with a range of 22% to 75% as originally reported). We then modified two steps of the pipeline that allow errors in the historical reads to be counted as genetic variation and that are not corrected by mapDamage: the treatment of overlapping reads and the calculation of genotype likelihoods (Fig. 1A). We first modified the treatment of overlapping reads. The DNA fragments in the historical samples (median of 77 to 131 bp) were about the same length as the reads (100 or 150 bp) or shorter, so the two reads of each pair covered the same bases. ANGSD treats the two reads of a pair as independent observations, so bases in the overlap are counted twice (*4*). A damaged or miscopied base in the fragment therefore carries twice the weight in the genotype likelihoods and can appear as a real variant. Clipping read overlaps (*5*) reduced heterozygosity losses to between 10% and 51% per species.

Next, we modified the calculation of genotype likelihoods. mapDamage rescaling corrects only for cytosine deamination and not for other errors (*3*). We replaced this analysis with ATLAS (*6, 7*), which jointly estimates the sequencing error rates and post-mortem damage patterns of each bird and includes them in the genotype likelihoods. We estimated these parameters for each bird from its reads at ultraconserved elements. Because little genetic variation is expected at these sites, differences among the reads that cover a site can be attributed to errors or damage and not to heterozygosity. The parameters of each bird were then used in the genotype likelihoods across its whole genome. With this approach, the loss of heterozygosity disappeared in all six species (Fig. 1A; change in heterozygosity -0.4% to +7%). Overall, these two modifications lowered the heterozygosity estimates of the historical samples by 25% to 74%, whereas those of the modern samples changed by less than 6%. Results were similar when we downsampled all birds to the same depth (change in heterozygosity: -1% to +8%).

A uniform signal of population expansion, *i.e*., strongly negative Tajima’s *D* in the historical samples of all 62 species, points to a shared technical artifact rather than shared demography. The same errors described above explain this signal, and with it the reported contraction. Errors occur at different positions in each individual and therefore appear as variants carried by a single individual (singletons), and an excess of singletons lowers Tajima’s *D*. With the published pipeline, Tajima’s *D* of the historical samples was -1.0 to -1.6. It rose to -0.5 to -1.0 after clipping overlapping reads and to -0.2 to -0.6 once errors and damage were also modeled, the same range as in the modern samples (Fig. 1B). Tajima’s *D* of the modern samples changed by less than 0.2 across all steps. The rise in Tajima’s *D* between time periods thus reflects the removal of false rare variants from the historical samples rather than population contraction. In addition, Liu *et al*. use the reported correlation between Δ*D* and the losses of θ as evidence for population contraction. However, this argument corresponds to a circular logic, since Tajima’s *D* is directly computed from the two other statistics as the scaled difference between π (*i.e. h*) and θ_W_. Modeling the effect of Δθ or Δ*h* on Δ*D* therefore regresses a statistic on a quantity from which it was derived and with which it should always be correlated regardless of the underlying biology.

Liu *et al*. report *F*_ST_ of 0.05 to 0.10 between time periods in 61 of 62 species and interpret it as drift caused by declining effective population sizes. These values are explained by sample size, with a small contribution from errors in the historical reads. The default *F*_ST_ estimator in ANGSD (*2, 8*), used in the original analyses, is upwardly biased at small sample sizes. With four or five individuals per time period, rare variants are often seen in only one time period by chance, and the estimator scores a variant on a single chromosome as 1/(*n* − 1), where *n* is the number of chromosomes sampled across both periods. Two samples from the same population therefore give an *F*_ST_ of ∼0.067 with four individuals per period (1/15) and ∼0.053 with five individuals (1/19). In our reanalysis, the default estimator gave 0.066 to 0.073 in the three species with four individuals per time period and 0.053 to 0.057 in the two with five individuals (Fig. 1C), close to these expectations. With Hudson’s *F*_ST_ estimator, which corrects for sample size (*9*), *F*_ST_ was 0.002 to 0.006 under the published pipeline and indistinguishable from zero once errors and damage were modeled (−0.001 to 0.003).

Together, our two modifications lowered *F*_ST_ by only 0.001 to 0.004 with either estimator, so most of the reported differentiation reflects sample size. We excluded *T. subunicolor* from this analysis because two of its historical birds were full siblings, which violates the assumption of independent samples and by itself increases *F*_ST_.

The genetic statistics reported by Liu *et al*. for all 62 species suggest that the artifacts we uncovered are likely not limited to the six species we reanalyzed here. Across species, historical heterozygosity exceeded modern heterozygosity by a nearly constant amount (0.0046; slope of 0.98; Fig. 1D). Errors add false heterozygous sites at a rate set by the error rate and not by the true diversity of a species (*10*), which explains a similar absolute difference in every species without invoking genetic drift. Liu *et al*. ruled out DNA degradation as the cause of the higher historical heterozygosity, arguing that degradation would affect each specimen differently and reporting that the historical birds of each species instead had similar heterozygosity. However, their published estimates show the opposite: heterozygosity varied three times as much among the historical birds of a species as among its modern birds (higher standard deviation in 55 of 62 species; Fig. 1E).

The reported losses are also difficult to reconcile with population genetic theory. Under genetic drift alone, heterozygosity declines by a factor of 1 − 1/(2*N*_e_) per generation, so losing the reported average of 43% to 49% over ∼20 generations (*1*) implies effective population sizes (*N*_e_) of 18, and 15, respectively, and no immigration. Yet all 62 species are common birds listed as Least Concern (*1*), with large populations that are typically connected by gene flow with high dispersal ability due to flight.

Liu *et al*. assembled an exceptional dataset of historical and modern genomes from 62 species. Temporal comparisons of this kind are a powerful way to detect genomic erosion and to inform conservation. However, our reanalysis shows that the reported loss of genetic diversity, population contraction, and differentiation between time periods are not supported by their data analysis. Liu *et al*. concluded that species listed as Least Concern had lost more genetic diversity than the 10% threshold of the Kunming-Montreal Global Biodiversity Framework and called for genomic metrics to be rapidly integrated into conservation frameworks. The conservation implications drawn from these findings are far-reaching. For example, the published loss (∼75%) in *C. hypoxanthus* would make this IUCN Least Concern species a priority for urgent conservation intervention under the framework’s genetic indicator. However, the data do not support this. We agree that genomic indicators should be integrated into biodiversity monitoring, but they will advance conservation outcomes only if they rest on sound study design and are robust to technical artifacts. Temporal studies should therefore demonstrate that their pipelines yield unbiased estimates of both historical and modern samples before testing for genomic erosion.

## Materials and Methods

We downloaded the raw reads of six species (*Chelidorhynx hypoxanthus, Enicurus scouleri, Trochalopteron subunicolor, Leiothrix lutea, Eumyias thalassinus, Ficedula strophiata*) from the Genome Sequence Archive (CRA032748 and CRA020079) and their reference assemblies from the Science Data Bank (https://doi.org/10.57760/sciencedb.17191). We reproduced the published pipeline following the methods and deposited scripts of Liu *et al*. (*1*) (https://doi.org/10.57760/sciencedb.32463). Reads were deduplicated and trimmed with BBTools v39.01 (*11*), mapped to the autosomes of the reference assembly with BWA-MEM v0.7.17 (*12*), and duplicates were marked with GATK v4.0.3.0 (*13*). Base qualities of the historical samples were rescaled with mapDamage v2.2.1 (*3*). Putatively neutral sites (GERP < 0) (*14*) were obtained by transferring the GERP scores of the zebra finch (Ensembl release 113) to each reference assembly with LASTZ v1.04.52 (*15*) and liftOver (*16*), and the analyses used the reads that overlapped between them, as in the deposited scripts. Genotype likelihoods were calculated with ANGSD v0.928 (-GL 1 -remove_bads 1 -only_proper_pairs 1 -minMapQ 30 -minQ 20) (*2*).

We then clipped read overlaps with clipOverlap (bamUtil v1.0.15) (*5*) and recalculated the genotype likelihoods with ANGSD. Next, we ran ATLAS v2.0.5 (*6, 7*) on the clipped alignments without mapDamage rescaling. Sequencing error rates and post-mortem damage patterns of each bird were estimated with the estimateErrors task at ultraconserved elements. We located these elements by mapping the probes of the tetrapod 5k set (*17*) to each reference assembly with BWA-MEM2 v2.2.1 (*18*), keeping autosomal probes that mapped uniquely with mapping quality ≥ 20 and extending them by 100 bp on each side. Genotype likelihoods that included these parameters were calculated with the GLF task, with the same mapping and base quality filters as in ANGSD.

Heterozygosity of each individual was calculated as the proportion of heterozygous sites in its site frequency spectrum, estimated with realSFS in ANGSD. For each time period, we estimated the folded site frequency spectrum at the sites where every individual had data and calculated Tajima’s *D* in windows of 50 kb with steps of 20 kb with thetaStat; we report the mean across windows. *F*_ST_ was estimated with realSFS from the two-dimensional site frequency spectrum of the two time periods, with the default estimator (-whichFst 0) (*8*) and with Hudson’s estimator (-whichFst 1) (*9*). To downsample all birds to the same depth, we subsampled the read pairs of every bird to the depth of the least covered bird of its species with SAMtools v1.21 (*19*). Full siblings in *T. subunicolor* were identified using the KING-robust kinship (*20*), estimated from the two-dimensional site frequency spectrum of each pair of individuals.

For the 62 species, we extracted the heterozygosity of the 588 individuals from table S1 of Liu *et al*. (*1*). The dashed line in Fig. 1D is a major axis regression of the historical and modern means of the species. Reanalysis was run as a Snakemake v8.24 workflow (*21*).

## Data and materials availability

No new sequencing data were generated for this study. The sequencing reads reanalyzed here were published by Liu *et al*. (*1*) and are available from the Genome Sequence Archive (accessions CRA032748 and CRA020079), and the reference assemblies are available from the Science Data Bank (https://doi.org/10.57760/sciencedb.17191). The workflow used for the reanalysis is available at https://github.com/jferrerobiol/historical-modern-heterozygosity-snakeflow.

## References

1. R. Liu, Y. Liu, F. Wu, D. Yan, F. Dong, Science 394, 525–528 (2026).

2. T. S. Korneliussen, A. Albrechtsen, R. Nielsen, BMC Bioinformatics 15, 356 (2014).

3. H. Jónsson, A. Ginolhac, M. Schubert, P. L. F. Johnson, L. Orlando, Bioinformatics 29, 1682–1684 (2013).

4. R. N. Lou, A. Jacobs, A. P. Wilder, N. O. Therkildsen, Mol. Ecol. 30, 5966–5993 (2021).

5. G. Jun, M. K. Wing, G. R. Abecasis, H. M. Kang, Genome Res. 25, 918–925 (2015).

6. V. Link et al., bioRxiv 105346 (2017).

7. A. Kousathanas et al., Genetics 205, 317–332 (2017).

8. J. Reynolds, B. S. Weir, C. C. Cockerham, Genetics 105, 767–779 (1983).

9. G. Bhatia, N. Patterson, S. Sankararaman, A. L. Price, Genome Res. 23, 1514–1521 (2013).

10. G. Achaz, Genetics 179, 1409–1424 (2008).

11. B. Bushnell, BBTools, version 39.01 (2022); https://sourceforge.net/projects/bbmap/.

12. H. Li, arXiv:1303.3997 [q-bio.GN] (2013).

13. G. A. Van der Auwera et al., Curr. Protoc. Bioinformatics 43, 11.10.1–11.10.33 (2013).

14. E. V. Davydov et al., PLOS Comput. Biol. 6, e1001025 (2010).

15. R. S. Harris, thesis, The Pennsylvania State University (2007).

16. A. S. Hinrichs et al., Nucleic Acids Res. 34, D590–D598 (2006).

17. B. C. Faircloth et al., Syst. Biol. 61, 717–726 (2012).

18. M. Vasimuddin, S. Misra, H. Li, S. Aluru, in 2019 IEEE International Parallel and Distributed Processing Symposium (IPDPS) (IEEE, 2019), pp. 314–324.

19. P. Danecek et al., GigaScience 10, giab008 (2021).

20. R. K. Waples, A. Albrechtsen, I. Moltke, Mol. Ecol. 28, 35–48 (2019).

21. F. Mölder et al., F1000Research 10, 33 (2021).

